# A framework for exploiting evolutionary regulatory sequence diversity for large-scale synthetic biology

**DOI:** 10.64898/2026.12.18.775146

**Authors:** Guadalupe Alvarez-Gonzalez, James J Williamson, Stuart Fulton, Eleanor L Ludlam, Harry MB Ellis, John T Heap, Benjamin A Blount

**Author notes:** Corresponding authors. (GA-G), (BAB).

## Abstract

In synthetic biology, DNA toolkits commonly rely on regulatory parts characterised in isolation. As designs increase in complexity and size, emergent properties between these parts and their context can arise that compromise the assembly, integrity and long-term stability of constructs. To address this, we developed a hierarchical framework for identifying regulatory sequences across evolutionarily divergent species, that selects candidates against five criteria simultaneously: functional diversity, unintended context-dependent activity, homology to the host genome, sequence repetition and homology within the library, and compatibility with existing DNA assembly methods. Using this framework we generated a highly sequence-diverse collection of promoters and 3’UTRs for *Saccharomyces cerevisiae*. From this collection, unsupervised clustering-based sampling selected a diversified subset of 225 promoters and 226 3’UTRs for characterisation. Gene expression from these parts spanned three orders of magnitude and both mirrored and extended beyond the distributions of their endogenous orthologues. We additionally provide over 6,000 sequences meeting the same design criteria. We further demonstrate the use of the diverse characterised parts in combinatorial multi-gene pathways, showing improved genetic stability over constructs derived from less diverse toolkits. The framework developed here provides a generalisable approach for generating regulatory sequence libraries for stable, large-scale synthetic genetic designs.

## 1. Introduction

One of the primary objectives of synthetic biology is to design, assemble and deploy genetic circuits and pathways capable of producing new biological functionalities. This has traditionally involved the use of defined biological components, or “part lists”, which are selected and combined according to their individual functions^1–5^. In particular, regulatory parts are often characterised using discrete metrics such as transcriptional strength and library dynamic range, which inform their selection for applications such as balancing complex metabolic pathways. Indeed, such toolkits have underpinned much of the metabolic engineering, biosensing and circuit design work to date^6^. However, as the field moves towards constructing and extensively redesigning entire chromosomes and genomes, new constraints emerge for regulatory library design. Yeast-based assembly that enables DNA constructs exceeding 100 kb, and synthetic chromosomes that introduce hundreds of novel transcriptional units (TUs) are now emerging as a possibility ^7–14^. Transcriptional regulation becomes a complex design layer at this scale, as gene expression across an entire chromosome must be coordinated and specified at the point of construction. At this scale, regulatory toolkits are no longer simply a collection of interchangeable parts, but a system in which collective properties emerge from the composition and interactions of its components. These interactions can give rise to failure modes that part characterisation alone does not capture, whether because they emerge only in combination or because they carry no cost until parts are assembled at scale.

The first of these constraints is sequence redundancy. Sequence homology has been central to developing large-scale assembly methods^12,15–17^, but repetition at unintended positions compromises the fidelity and stability of synthetic constructs. Relatively short stretches of 30bp perfect identity are sufficient to trigger *in vivo* homologous recombination (HR) in *Saccharomyces cerevisiae* under selective pressure^18,19^, while the minimum efficient processing segment for RecBCD-dependent recombination in *Escherichia coli* is approximately 23-27 bp^20,21^. HR frequency scales with the length of the shared homology^20,22^, and where such sequences occur at multiple non-allelic positions, they can provide a substrate for ectopic recombination, and so for translocation or integration at an unintended locus^23^. The consequences of sequence redundancy affect the design–build–test–learn cycle: reducing synthesis and assembly fidelity^24,25^, promoting unintended deletions, duplications and chromosomal rearrangements during propagation^23,26–28^, and confounding NGS read alignment and construct validation^29,30^. Assembly efficiency and evolutionary stability are arguably the most consequential at chromosome-scale, since together they determine what can be constructed and whether it survives prolonged growth, and instability carries documented costs from pathway engineering to industrial fermentation^26,28^. Sequence redundancy issues arise at two levels, between the parts themselves and between those parts and the host genome. At either level, it can arise through exact repetition (i.e. the reuse of a part or a native part reproducing its locus), or through residual homology between sequences that are not identical. Synthetic biology in *S. cerevisiae* has relied heavily on small, curated collections of native sequences, including the extensively characterised Yeast Toolkit (YTK)^1^. Collections of this size already carry the first form of redundancy into multi-gene constructs, especially for 3’UTRs, and cannot approach the hundreds of transcriptional units a genome-scale design requires. Nor can they be extended with further native sequences without introducing the second: every native part is a perfect repeat of its locus, and increasing TU numbers likewise increases opportunities for recombination with the host genome.

Computational approaches have begun to address some of these limitations: model-guided design has produced well-defined large and diverse collections that display dynamic ranges matching or exceeding those of native parts^31–34^, and constraining the maximum length of shared exact sequence (L_max_) across a collection has been shown to reduce recombination and improve genetic stability^21^. However, exact-match criteria capture only uninterrupted sequence identity, overlooking regions of substantial but imperfect similarity that may still support recombination, especially when used repeatedly in hundreds of TUs. Most such libraries are produced by diversifying a variable region within a fixed regulatory scaffold, so the sequences that define it (e.g. UAS, binding motifs, core elements) are inherited by every member of the library^21,31,32,35^. Redundancy of this kind is therefore systematic rather than incidental, and the number of homologous pairs a design contains grows with the number of parts it carries. A shared scaffold also fixes the *trans*-dependencies of its members. Parts with common architectures may depend on the same transcription factors, and so binding sites compete for a finite pool, making cumulative expression directly dependent on the number of competing sites available^36–38^. In *S. cerevisiae* even the general transcription machinery is limiting, and synthetic circuits that engage host regulatory proteins carry fitness costs^39^. At genome scale, functional redundancy may be as limiting as sequence redundancy^40^, and how synthetic elements at this scale affect resource competition remains largely unexplored.

Evolutionary sampling offers a promising source for regulatory sequence diversity. For instance, rapid binding site turnover allows promoter sequences to diverge substantially while preserving regulatory output^41,42^, and orthologous promoters from diverged yeast species can accordingly retain their pattern of activation and repression in *S. cerevisiae* at no fitness cost^43^, with some matching the expression levels of their counterparts^44^.This portability may be facilitated by conserved features of promoter chromatin organisation, including nucleosome-free regions, which persist across 12 yeast species spanning some 250 million years of divergence^45,46^. Beyond fungi, extant and ancestral mammalian RNA polymerase III promoter sequences have been shown to reproducibly drive a range of prime editing activities in human and mouse stem and cancer cell lines, including 7SK promoters that match or exceed those conventionally used in these cell lines^47^. Ported native sequences can nonetheless carry undesired properties from their original context. For instance, many yeast promoters are bidirectional, producing cryptic antisense transcripts from the same nucleosome-free region that drives sense expression^40,48–50^. Such properties do not follow from evolutionary origin and have to be screened for at the point of selection.

Here, we develop a hierarchical framework that extracts regulatory parts across divergent species and constrains the given candidate sequences according to five system criteria: maximisation of functional diversity; minimisation of unintended context activity; minimisation of homology to the host genome (inter-homology), and to the rest of the library (intra-homology); and compatibility with commonly used assembly methods. Using this framework we then validate and characterise sequence-diverse parts that are capable of driving expression tuning across three orders of magnitude. Finally, we demonstrate how these diversified regulatory sets can be leveraged to produce multi-gene pathways that result in greater genetic stability.

## 2. Results and Discussion

### 2.1 A framework for selecting sequence-diverse *cis*-regulatory libraries

To identify constitutive promoter sequences, we selected 709 candidate genes with promoters previously classified as being polymerase II (pol II), TFIID-regulated and constitutively expressed in *S. cerevisiae*, and in which activities vary across conditions through a shared global scaling factor rather than condition-specific regulation^51^. The selected genes spanned functionality across distinct core processes, including translation and protein synthesis, transcription and chromatin organisation, cell cycle control and central metabolism. We then leveraged YEASTRACT+ and functional annotations to retrieve the corresponding gene orthologues across ten yeast species spanning approximately 82 to 642 million years of evolutionary divergence, from *Candida glabrata* to *Rhodotorula toruloides* **(Fig 1A**). Species with closer ancestry to *S. cerevisiae*, including those from the *Saccharomyces sensu stricto* clade, were excluded as extensive sequence identity remained across most of the selected loci. Full details on the genes, species and genomes used can be found in Supplementary Table S1.

**Figure 1.**
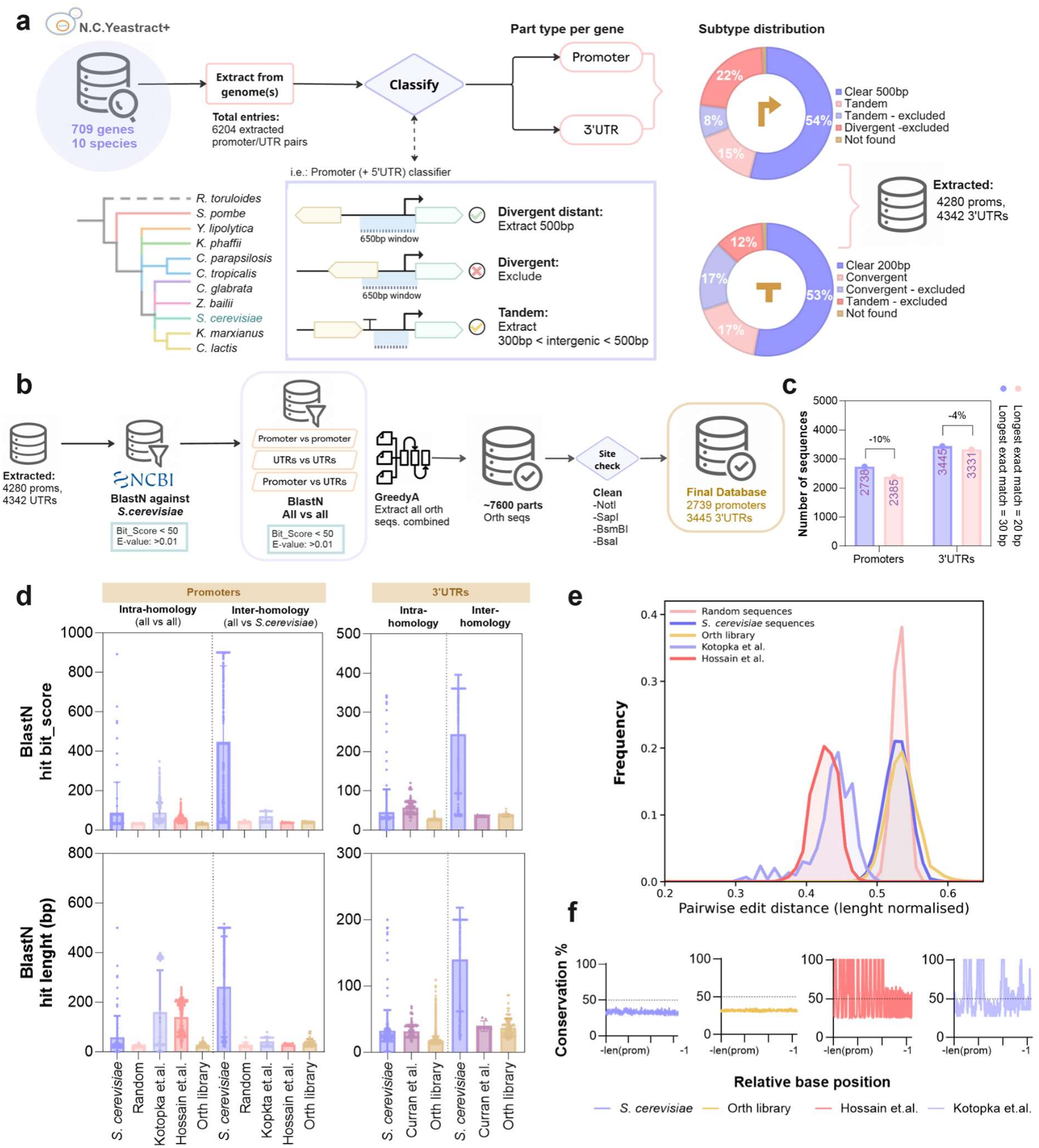
A homology-constrained framework for generating diversified *cis*-regulatory libraries. (a) Workflow and rules for extracting, classifying and filtering regulatory regions from the given list of input genes across 10 selected divergent yeast species. The promoter + 5’UTR classifier; the corresponding rules for 3’UTRs are described in the Methods section. Pie charts (right) show the final distributions of included and excluded sequences by category of their neighbouring structure. (b) Homology constraint workflow used to select a final database of highly diversified regulatory elements from the extracted regions: BLAST against the *S. cerevisiae* genome, all-versus-all BLAST between candidates, weighted greedy selection of a mutually non-homologous set, and removal of sequences containing cloning restriction sites. (c) Size of the resulting non-homologous libraries for promoters and 3’UTRs at a maximum exact repeat length (L_max_) of 30bp or of 20bp. (d) Distributions of hit BLAST bit scores (top) and alignment hit lengths (bottom) all-versus-all searches within each benchmarked library and extracted native *S. cerevisiae* sequences, for both promoters (left) and 3’UTRs (right). (e) Histogram of normalised pairwise edit (Levenshtein) distances between all sequence pairs within each library^21,32,51^, and within a random sequence control, shown as the proportion of pairs. (f) Conservation profiles from the multiple sequence alignment of each library, where the relative base position (x) is shown against the percentage of sequences carrying the most common base at that position (y). The library from Hossain et al^21^, contains two architectures with either a poly(A) or poly(T) tracts, which together would give a bi-modal profile, so only sequences with the poly(A) architecture are shown.

Pervasive and cryptic transcription, as well as bidirectional promoter activity are common across yeasts, and can be largely explained by their neighbouring context^48–50^. The first part of our framework therefore focused on locating and extracting the candidate orthologue regions while minimising unintended activity carried from their genomic context. Regulatory regions were first filtered based on the organisation of the adjacent coding sequences. Promoters were defined as the 500bp immediately upstream of the annotated CDS translation start codon, and thus include the putative promoter plus 5’UTR region. Candidate promoters were excluded when an oppositely oriented coding sequence initiated within 650 bp, thereby removing putative divergent regions, while tandem intergenic regions shorter than 300 bp were discarded to minimise regulatory overlap **(Fig. 1A**). Equivalent contextual constraints were applied to 3’UTRs in order to minimise unintended transcription. Of the 6,204 orthologue entries (from 7,090 possible gene-species pairs), close to 70% had a clear intergenic region with no overlapping or conflicting neighbouring genes, and we therefore retained 4,280 promoters and 4,342 3′UTRs that satisfied these contextual criteria (Fig. 1A).

Next, we addressed sequence redundancy, assessing direct repeats, pairwise sequence similarity between library elements, and homology to the host genome. To globally minimise these interactions, we developed a whole-library homology filtering strategy based on high-sensitivity BLASTN alignments. BLASTN was used with reduced word size (7-bp) and disabled low-complexity masking to enable detection of extended local homology beyond k-mer similarity alone. Homology was therefore evaluated using bit scores (*S*), an alignment-based metric that integrates sequence identity and alignment length, enabling detection of both uninterrupted sequence repeats and extended homologous regions containing mismatches. This provided a unified measure of similarity that could be calibrated against an equivalent perfect sequence match **(Fig. 1B**). We did this by defining a permissive threshold corresponding to an alignment equivalent of an imperfect 30-bp (2, -3 mismatches) or perfect 25-bp sequence identity match (bit score = 50) and removed regulatory elements that registered a hit exceeding this threshold against both the *S. cerevisiae* genome, and across all-versus-all promoter, 3’UTR and promoter-3’UTR comparisons. This acted as a filter for maximum shared repeats (L_max_) of 30bp across any given sequence, as well as extended homology. As homologous interactions can be resolved by removing either sequence involved in a single or multiple hits, conflicting sequences with significant homology were iteratively filtered using a weighted greedy algorithm that prioritised retention of parts with the lowest cumulative BLAST bit-score, generating a maximally orthogonal set of regulatory elements. It’s worth noting that the homology threshold can be adjusted according to the desired stringency of library design; however, lowering it increasingly captures short local similarities with limited additional protection against recombination, while disproportionately reducing library size and regulatory diversity.

Finally, the diversified candidate sequences were filtered to remove any members containing restriction sites incompatible with commonly used assembly methods, such as YTK and MYT^1,2^, in order to ensure direct compatibility (**Fig. 1B).** Together, the filtering pipeline refined the candidate set to yield a final toolbox of 2739 and 3445 diversified promoters and 3’UTRs respectively, hereinafter referred to as Orth elements, or libraries. Notably, and despite the permissive 30bp homology threshold used during filtering, 90% of promoters and 96% of 3’UTRs within the final library contained a maximum shared repeat (L_max_) of only 20 bp, which was also validated using the Repetitive Parts Calculator in *Finder* mode^21^ **(Fig. 1C**). This emergent increase in sequence orthogonality arose because removal of a number of highly connected homologous elements was sufficient to collapse residual homology networks, redistributing the remaining regulatory elements across a substantially broader sequence space. The final list of the complete set of Orth promoters and ‘3UTRs with full details can be found in Supplementary Table S2.

To assess how the Orth libraries compare with existing design strategies according to our homology criteria, we benchmarked them against three principal alternatives for generating diverse regulatory elements in *S. cerevisiae*: AI/ML-generated regulatory libraries^31,32^, synthetic libraries engineered to minimise sequence repetition^21^, and endogenous *S. cerevisiae* regulatory regions^51^. While both constraint-based synthetic toolboxes effectively reduced exact repeats across the library and showed relatively low homology to the host genome, analysis at the library scale revealed extensive residual sequence redundancy (**Fig. 1D**). In these libraries, regulatory elements aligned into dense homology networks built upon a constrained single architecture, preserving extensive opportunities for homologous interactions and shared *trans*-regulatory dependencies (**Fig. 1D**). In contrast, native regulatory parts exhibited broad sequence diversity with only discrete islands of similarity corresponding to related or duplicated loci (**Fig. 1D**). The Orth libraries generated here exhibited minimal host and intra-library homology, with residual hits limited to short, imperfect sequence matches consistent with near-random background similarity (**Fig. 1D**). Moreover, the complete all-vs-all edit-distance and Hamming distance (HD) matrices (>7.5M promoter and >11.8M 3’UTR pairwise comparisons) demonstrated that the Orth library occupied a sequence space comparable to naturally evolved regulatory regions from *S. cerevisiae* (HD median p_library = 0.732; S.c median = 0.73) approaching the diversity expected from random DNA (HD median = 0.75) and substantially exceeding the diversity of existing synthetic libraries (HD median = 0.583 and 0.508; **Fig. 1D-F; Fig. S1**). Collectively, these results demonstrate that combining evolutionary-derived regulatory elements with local and global homology constraints enables the generation of diversified regulatory libraries that retain the sequence diversity of naturally evolved systems while satisfying the additional orthogonality requirements of genome-scale engineering.

### 2.2 Clustering-based regulatory diversity sampling

To validate sequence function *in vivo*, we sought to individually synthesise selected elements in a MoClo-compatible vector and characterise them as individual clones. To make this tractable while still capturing as much of the underlying sequence diversity as possible, we developed an unsupervised sampling strategy to select a subset of Orth sequences for functional testing. Regulatory sequences were first embedded using a positional bag-of-words representation of sequence k-mers, in which TF-IDF-weighed k-mers were annotated as to whether they occurred within core, proximal or distal regions. Embeddings were then projected with UMAP and clustered with HDBSCAN, which clustered promoters and 3’UTRs into 15 and 13 discrete clusters, respectively, plus an unclustered noise group (Fig. 2). *S. cerevisiae* sequences and a random-sequence control group were also included as references but excluded from any subsequent selection. The random sequences collapsed into a single spaced group while noise points dispersed broadly throughout the projection, suggesting that the clusters were able to capture composition and structure present in the real sequences rather than arbitrary subsets. Cluster assignment was largely independent of species identity for both libraries (promoters, ARI = 0.024; 3’UTRs, ARI = 0.043; Fig. S2-S3), indicating that the resulting clusters grouped sequences by shared features and composition rather than by phylogenetic origin. GC-content was likewise distributed across clusters in both libraries, with two exceptions; two clusters of highly elevated GC-content dominated by sequences from *Yarrowia lipolytica* and *R. toruloides* (Fig. S2-S3). This likely reflects the background GC-rich genome of both of these oleaginous yeasts (51% and 62% GC-content, respectively), which are, along with *Schizosaccharomyces pombe*, also the most evolutionarily diverged species in the dataset. Together, these results gave us confidence that the clusters represent diversified cross-species sequence groups rather than unstructured noise. We therefore used cluster assignment to select the final subset for synthesis, sampling in proportion to cluster size so that the selection preserves the density of the underlying sequence space, allocating 25% of the total subset to the noise group, which are by definition the sequences least similar to any others in the library. This yielded a set of 225 promoters and 226 3’UTRs which provided a good representation across all 10 species and clusters for both elements (Supplementary Table S3; **Fig. S2 and Fig. S3)**.

**Figure 2.**
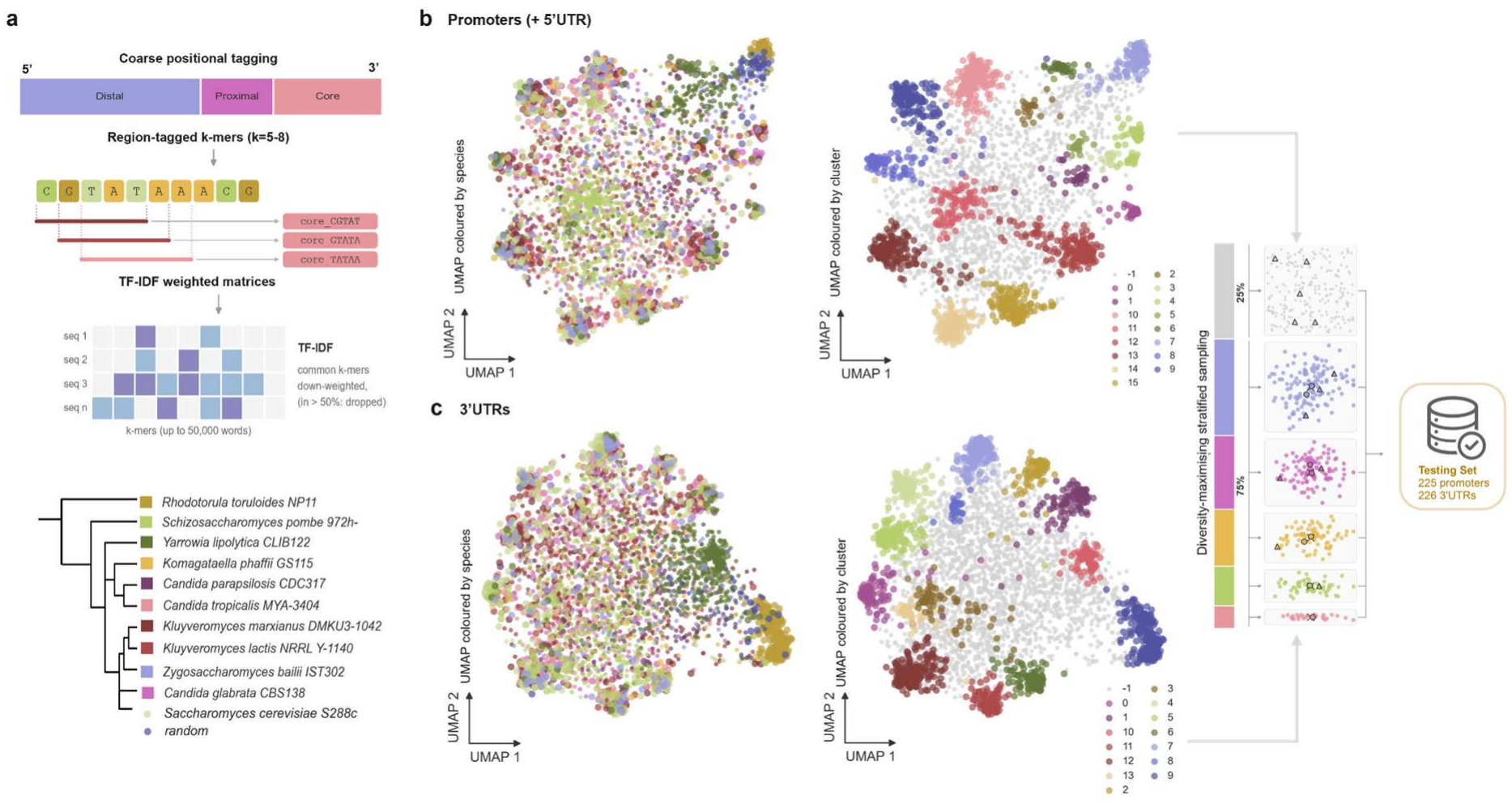
UMAP-based clustering for diversity-aware sampling of regulatory sequences. (a) Diagram of the workflow used for position-tagged k-mer vectorisation, shown for promoter sequences. (b, c) UMAP projections of the 2739 promoters and 3445 3’UTRs from 10 species, coloured by species (left) and by cluster (right). HDBSCAN identified 15 and 13 clusters of promoters (b) and 3’UTRs (c), respectively. Gray points show unclustered sequences as a noise (-1) group. In both projections, *S. cerevisiae* and a random-sequence control are included as references but were excluded from sub-selection. (d) Diversity aware stratified sampling strategy. Clusters from the 50D UMAP were used as strata for sampling, where a fixed 25% was drawn at random from unclustered sequences (noise; -1) and the remaining 75% was allocated across clusters in proportion to their size.

### 2.3 Orthogonal cis-regulatory libraries mirror native regulatory landscapes

Parts intended for dense, multi-TU constructs should be characterised for unintended activity as well as the intended output^52^. We therefore designed two centromeric dual-reporter vectors; a promoter reporter to measure promoter strength and unintended bidirectional transcription, and a 3’UTR reporter to assess termination efficiency and cryptic transcription (Fig. 3A). By measuring these, we also tested the filtering strategy directly, since sequences with bidirectional or cryptic activity should have been removed at selection.

**Figure 3.**
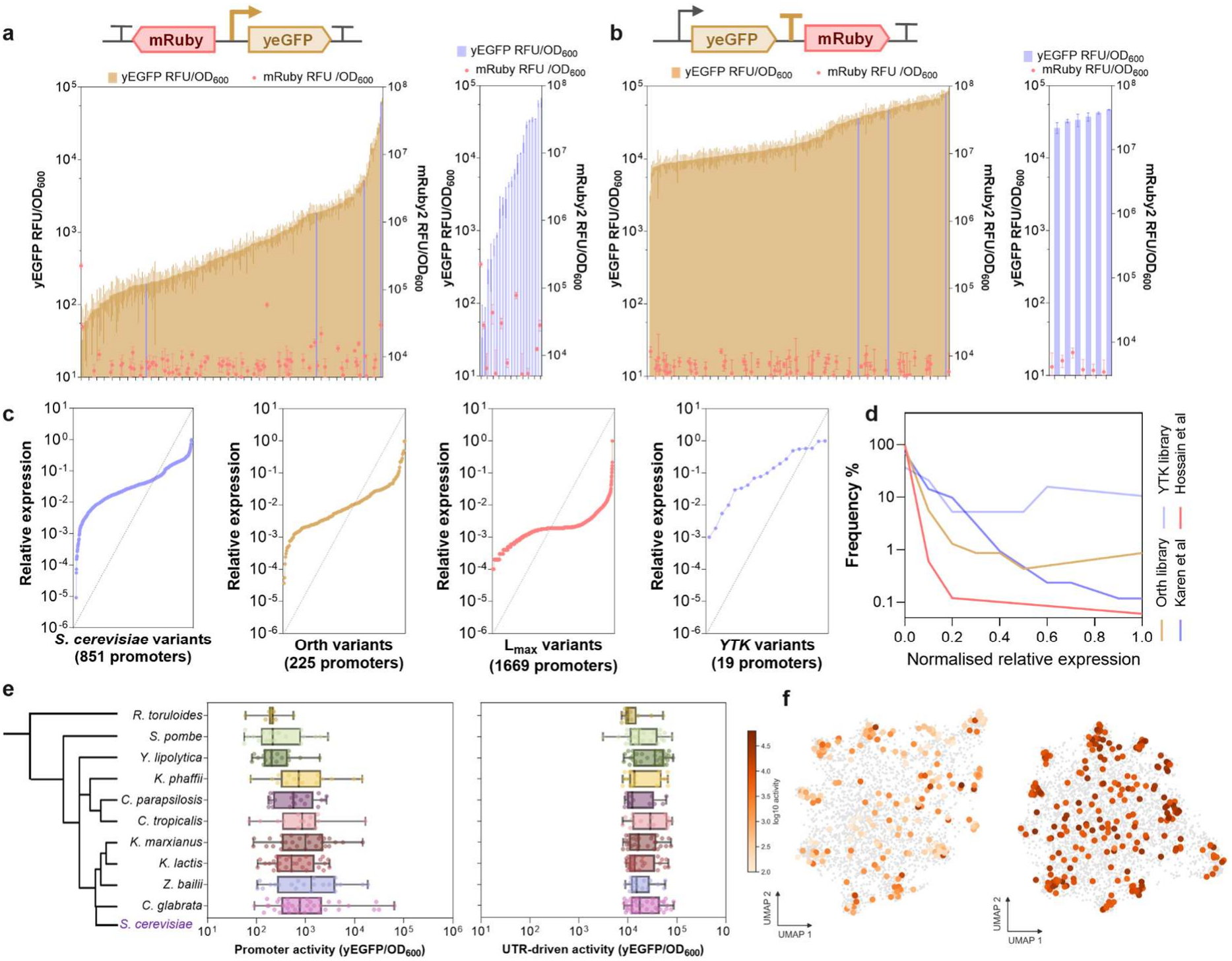
Functional characterisation of diversified promoters and 3’UTRs in yeast. (a) Top, schematic of the dual-reporter vector used to screen promoter sequences; every promoter sequence tested was fixed with the tPGK1 terminator. Bottom, yeGFP and mRuby fluorescence normalised to OD600 or the orthologue library (left) and the YTK promoter set (right). In the orthologue set, bars in light purple are the reference promoters (weak, medium, pPFY1 and strong) included for comparison. (b) As in (a), for the 3’UTR libraries; every 3’UTR tested was fixed with the pPGK1 promoter. Light-purple bars in the orthologue library are the YTK-reference 3’UTRs (weak, medium and strong) included for comparison. For all characterisation data, bars show the mean of three biological replicates (N = 3; ±SD). (c) Expression distributions for all promoter sequences reported and tested in *S. cerevisiae* from native origin^51^, this study’s Orth variants, L_max_ constrained variants^21^ and YTK variants^1^. (d) Frequency of sequences in each of the sets in c as a function of normalised relative expression. (e) Promoter (left) and 3’UTR (right) activity ranges obtained by species of origin. Box plots show the median and interquartile range, whiskers extend from minimum to maximum, points are all individual sequences (f) UMAP overlays of measured expression on the sequence projections from Fig. 2 for promoters (left) and 3’UTRs (right). Points are coloured by log_10_ activity with the same colour scale in both panels; light grey points are the library sequences without measurements.

We assembled each individual Orth part, along with those from the YTK toolkit, into the corresponding vector in *S. cerevisiae* and individually measured their expression outputs in synthetic complete (SC) medium. Reverse-direction expression signal was calibrated against forward mRuby expression driven by the weakest and intermediate (pREV1, and pRPL18) YTK promoters^1^, so that any candidate within or over these levels could be scored as bidirectionally active. The Orth promoter library displayed forward expression levels that spanned by three orders of magnitude (1,170-fold range), and only one sequence showed bi-directional activity levels above the weakest control, corresponding to the promoter region of the ACT1 gene from *S. pombe* that, on further investigation contained a divergent sequence encoding long coding RNA directly upstream. In contrast, YTK promoters spanned a narrower 250-fold expression range yet showed that 4 out of the 19 parts displayed bi-directional activity (Fig. 3A). Furthermore, the Orth 3’UTR library modulated reporter expression of the pPGK1 native promoter by over 50-fold, compared to the 2.5-fold relative possible expression tuning achieved using the YTK toolkit (Fig. 3B). None of the 3’UTRs showed any significant level of overlapping transcription for either library. All promoters and 3’UTR tested sequences and their transcriptional readouts are included in Supplementary Table S3.

We next overlaid the measured expression levels onto the UMAP projection. Expression differed across both clusters and species (Kruskal-Wallis, p<0.05 for both; **Fig. 3F**), but effect sizes were small and so no single cluster was significantly enriched for either high or low-expression. Instead, expression varied broadly within and across clusters. This is consistent with our broader view of the resulting diversity: rather than a single global determinant of activity, as seen in constraint-based libraries, each cluster may represent a distinct region of a more diffuse, multi-peaked regulatory landscape. Practically, this suggests that k-mer based embeddings can be an efficient tool for stratified sampling across an already maximally dispersed sequence space without biasing selection toward any particular outcome, including within the two clusters that were driven by compositional (GC) features. Moreover, while our main goal here was to characterise the diversified set, the resulting dataset also paired sequence features with measured activity for orthologue sequences across ten species in a fixed trans environment. Further analysis could provide insight into which sequence features determine output, and how they diversify across phylogeny whilst retaining function.

More notably, the overall expression landscape afforded by the 225 Orth promoters closely mirrored that of native *S. cerevisiae* promoters, even in the absence of conserved sequence features or a pre-defined regulatory architecture (Fig. 3C-D). Endogenous *S. cerevisiae* constitutive promoters occupy a long-tailed distribution dominated by weak activity levels, and a small percentage of exceptionally strong ones. The Orth library reproduced this distribution, capturing both the uniformity (93% of native and 96% of Orth library sequences can afford weak to medium uniform transcriptional outputs) and a deep sparse upper tail of remarkably high expression that even exceeded that of the top native parts (0.2% and 1% of native and library promoters, respectively), that alone can tune expression by three orders of magnitude. The YTK toolkit showed a more discrete distribution, enriched for intermediate-to-strong promoters (Fig. 3C-D, **Fig. S4**). Indeed, a combinatorial yeGFP library built with a reduced Orth set (19 promoters, 6 3’UTRs) selected to match the expression profile of YTK parts, showed an expression distribution comparable to that obtained with YTK parts **(Fig. S4**). The YTK toolkit was curated according to this enrichment, which is suitable for small multi-gene pathways. This distinction therefore is also a reminder of a key principle for synthetic genome design: it requires access to broad and finely distributed control, where most functions operate within a lower dynamic range, but specialised ones rely on rare high outputs.

### 2.3 Orthologous *cis*-regulatory libraries maintain pathway stability

Having characterised the individual Orth parts, we next assessed whether their diversity could support construction of a larger system without compromising stability. For this, we sought to combinatorially assemble a multi-gene pathway in which each transcriptional unit was paired with the full Orth promoter and 3’UTR libraries. To benchmark against possible recombination substrates that could arise from both whole part repetition within the pathway and with the genome, we built the same library using YTK parts (19 promoters and 6 UTRs). We chose to assemble the well-tolerated carotenoid biosynthesis pathway (crtE, crtI and crtYB) in which β-carotene is produced from mevalonate-derived precursors in *S. cerevisiae*, as it can qualitatively report on construct integrity through pigmentation phenotype. Flux through this pathway has previously been increased by overexpressing the catalytic domain of HMG1 (tHMG1); we instead introduced mvaS and mvaE from *Enterococcus faecalis*, both to avoid homology to the native HMG1 gene, which could confound identifying the sources of sequence repetition, and because these enzymes make the output more sensitive to the balanced expression of the five units (**Fig. 5A)**. Parts were sampled from prepared equimolar libraries and the two sets assembled in parallel, giving final theoretical pathway libraries of 1.9 × 10¹⁰ (YTK) and 4.3 × 10²³ (Orth) potential designs.

Because parts were sampled independently at each position, the proportion of designs carrying a repeated element was set by the size of each pool relative to the number of transcriptional units (**Fig. S5**). For *k* units drawn with replacement from a pool of *N* parts, the probability that a design contained at least one repeated part of that class was:

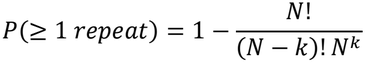

Where promoters and UTRs came from separate pools, this applied to each independently, and the smaller pool dominated. As such, for the YTK-derived five-gene pathways (19 promoters and 6 3’UTRs), 43.6% of designs were expected to carry a repeated promoter, while 90.7% a repeated UTR, and so a total of 94.8% were expected to carry at least one repeated element. With our larger Orth libraries, the combined probability is reduced to only 8.4%. Moreover, these predictions considered only the exact reuse of a complete part and so represented a lower bound on total sequence redundancy, which could also arise between distinct parts and between the host’s genome. For the Orth pathway, this approximates its total redundancy, whilst for YTK, 94.8% represents only a minimum.

Therefore, in order to capture the unbiased diversity of the assemblies, we first transformed them into recA⁻ *E. coli* strains and sequenced the resulting pools before exposure to *S. cerevisiae*. The observed repetition matched the calculated frequencies across both libraries, with the YTK library exceeding both predictions (52.8% of unique sequencing reads carried a repeated promoter, and 94.5% a repeated 3’UTR; N = 91 fully assembled, **Fig. 4B**), and only 8.9% of Orth libraries carried any repeat (N = 124 fully assembled). Repetition in the YTK pools also extended well beyond two copies, for instance 22% of designs carried three repetitions of a single 3’UTRs and 6.6% carried four (**Fig. 4B**). To test whether this repetition reflected pool size rather than uneven part representation or position-specific assembly bias, we scored for every pair of positions the fraction of reads in which both carried the same part (**Fig. S5**). Values were distributed across all pairs rather than concentrated in any one site: 0–11% for YTK promoters and 15–31% for YTK 3’UTRs, and 0–2% for both classes in the Orth library. This confirms repetition in the benchmark library is therefore a property of its size, distributed across the construct, rather than an artefact of a single over-represented part or TU.

**Figure 4.**
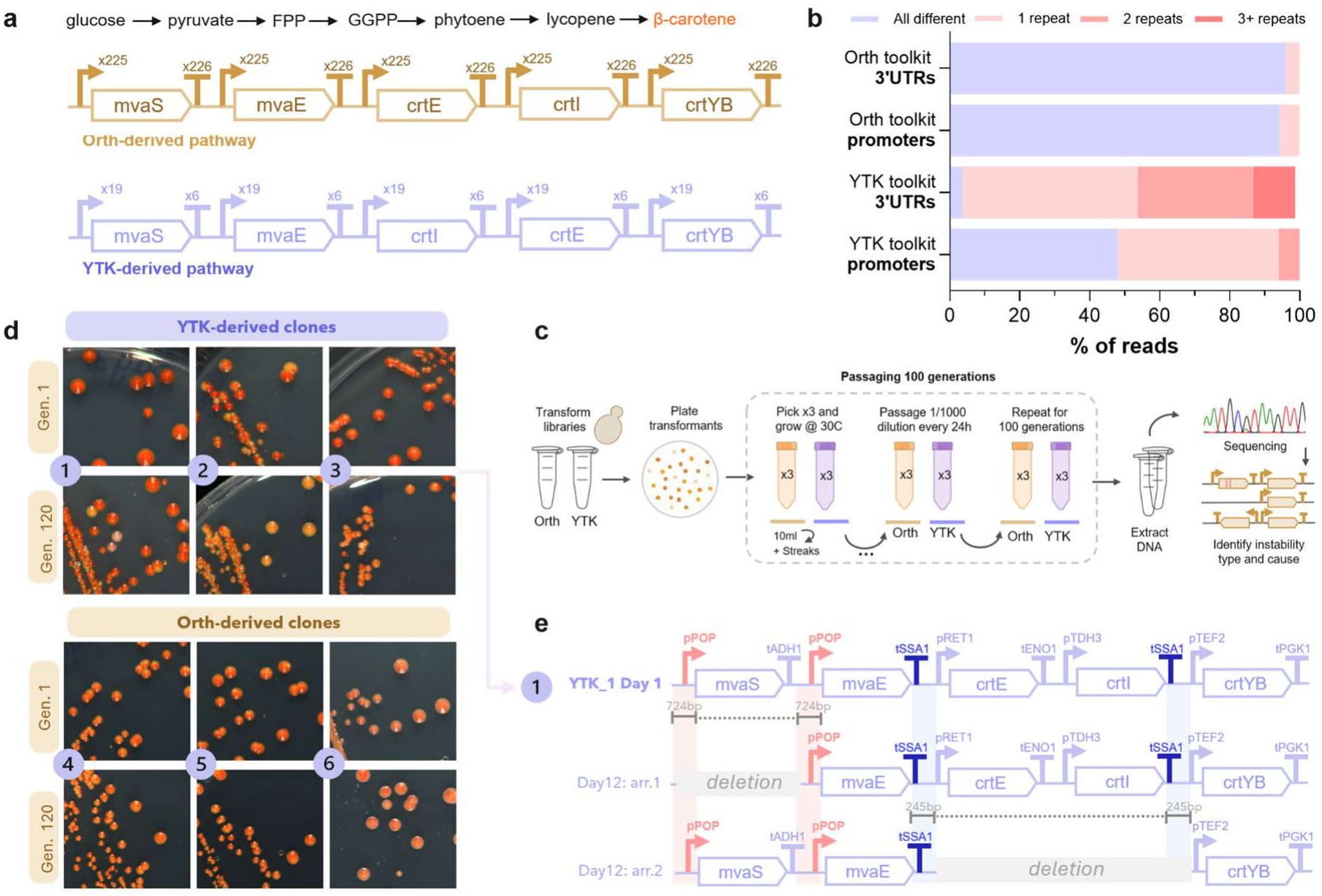
Diversified regulatory libraries maintain pathway stability. (a) Combinatorial β-carotene pathways built with the diversified Orth (top) and YTK (bottom) regulatory set. (b) Sequencing of the Orth and YTK-derived libraries from recombination-deficient *E.coli* shows the percentage of constructs with unique versus repeated parts. (c) Workflow for serial passaging and sequencing of library clones after transformation in S. cerevisiae. (d) Plates of three selected clones from the YTK (top) and Orth (bottom), re-streaked from glycerol stocks of day 1 and day 12 (approximately 120 generations). Full pictures and sequencing results obtained from clones are shown in Fig. S6. (e) Example colonies from YTK clone 1 at day 12 with altered phenotypes, in which sequencing showed deletion of pathway genes by recombination between repeated parts. Sequencing results of all variants are shown in Fig. S6.

In principle, 94.8% and 8.4% of the YTK and Orth libraries, respectively, carried a substrate for rearrangement from part reuse alone. We therefore next wanted to assess the structural integrity of these constructs over long-term propagation in *S. cerevisiae,* where every native part has a direct chromosomal counterpart and a highly active HR machinery. We transformed both carotenoid libraries into *S. cerevisiae*, and 42 colonies from each library were individually grown to saturation, glycerol stocked and thereafter passaged daily at a 1:100 dilution into 0.5 ml of fresh medium, with and without selection, for two weeks (≈90 generations). Under no selective pressure, pigmentation declined in every population, irrespective of library, at a similar rate, though never to complete loss (data not shown). Under selection, pigmentation was retained in all wells of both libraries, and spot plating revealed no significant differences between YTK and Orth populations, although sectored colonies were visible for most YTK clones. We next isolated individual colonies from glycerol stocks of three randomly selected clones with comparable pigmentation from the starting generation of each library, and passaged each individually in 10 ml cultures, diluting 1:1000 daily for two weeks (≈10 generations per passage, ≈140 generations in total; Fig. S5). Whole plasmid sequencing of the starting clones confirmed that each of the three YTK clones carried at least one repeated element whereas none of the Orth clones did. Again, bulk culture pigmentation remained uniform in both sets throughout propagation. Re-streaking onto solid medium, however, resolved differences that bulk measurements didn’t reveal: by day 6 (≈60 generations) two YTK cultures (YTK_c1 and YTK_c3) produced colonies of visibly distinct pigmentation, and the third (YTK_c2) was heterogenous by day 1 (Fig. 4D). In contrast, all three Orth cultures remained uniform throughout (Fig. 4D-E). At day 12 (≈120 generations), we sequenced YTK variant colonies with distinct phenotypes. In two of the three clones, the construct had recombined at least one of the repeated junctions, with deletion endpoints coinciding with the repeated regulatory parts and where the intervening transcriptional unit(s) had been deleted (Fig. 4A). In one of these, crtYB had additionally been duplicated, with breakpoints mapped to a 28 bp repeat formed by the assembly scar plus matching sequence in the adjacent regulatory region and which was present in three copies (Fig. S5). We were unable to recover DNA from any of the selected colonies from YTK_c2, nor from a less intense phenotype that was recurrent in clone 3 re-streaks, either by plasmid isolation and transformation into E. coli or by PCR. We thus hypothesise these constructs had been integrated into the chromosome at one of the repeated part loci, although this remains unconfirmed. In contrast, all constructs recovered from the Orth cultures were identical to their day 1 sequences, remaining unchanged across approximately 120 generations.

Taken together, these experiments demonstrate that sequence diversification improves the stability of multi-gene constructs in yeast. Nearly every YTK construct contained at least one repeated element, and recombination at these repeats resulted in the loss of intervening genes and thus functional phenotype, whereas constructs from the diversified library remained unchanged. As the number of transcriptional units increases, so too do the potential interactions between homologous sequences, while native part collections remain constrained by the sequence diversity of the host genome. Stability at scale is therefore not simply a property of construct design, but of the sequence diversity available in the underlying toolkit.

## 3. Conclusion

Overall, this work establishes an integrated perspective on regulatory part selection for genome-scale engineering, highlighting the importance of considering individual parts within the context of the larger genomic systems they are intended to support. Functional output, transcriptional context, homology and repetition within the collection and to the host genome, and trans-acting dependencies are all important considerations in part design. Our framework demonstrates that, considered together, these factors determine whether parts can be assembled, maintained and function as intended within larger genetic systems. Our collection of 225 characterised promoters and 226 characterised UTRs provide an immediate resource for constructing complex multi-gene pathways, gene clusters and chromosome-scale assemblies in *S. cerevisiae*. Readily compatible with established cloning workflows, including YTK, these parts support expression levels exceeding those of their endogenous orthologues and offer improved genetic stability through reduced sequence homology and repetition. We additionally provide over 6,000 sequences meeting the same selection criteria, extending the available sequence pool for genome-scale engineering and providing a resource for investigating regulatory behaviour and trans-acting dependencies at scale. Beyond the collection itself, the filtering framework and sampling strategy are readily transferrable to other hosts and extensible to custom sequence collections. Substituting the reference genome adapts the selection to any host, while the top-down filtering approach allows the candidate pool to expand through the inclusion of additional genomes and/or metagenomic datasets. Broader phylogenetic sampling could also shed light on phylogenetic distances that best balance functional conservation against sequence divergence. Furthermore, the regulatory properties in the resulting collection can also be tailored through the choice of input genes. While we selected constitutively expressed genes, targeting genes from metabolic pathways or other context-dependent and tightly regulated processes could yield collections enriched for regulatory parts responsive to specific environmental signals or inducers. Together, we envision these selection principles becoming an integral part of large-scale genetic design, where compatibility across collections is considered alongside individual part function, ultimately supporting the design and assembly of increasingly complex synthetic chromosomes and genomes.

## 4. Materials and Methods

### Strains and media

*E. coli* NEB 10-beta (New England Biolabs; NEB) was used as the cloning and plasmid propagation host. *S. cerevisiae* BY4741^53^ was used as the host strain for the characterisation of all parts and constructs and for stability experiments. Luria Bertani medium was used for bacterial growth, supplemented with chloramphenicol (35 µg ml^−1^), ampicillin (100 µg ml^−1^) or kanamycin (50 µg ml^−1^) as appropriate. YPD (10 g l^−1^ yeast extract, 20 g l^−1^ peptone, 20 g l^−1^ glucose) was used for non-selective yeast growth and synthetic complete (SC, 6.7 g l^−1^ yeast nitrogen base, 1.4 g l^−1^ yeast synthetic drop out medium supplement supplemented with histidine (20 mg l^−1^), leucine (120 mg l^−1^), tryptophan (20 mg l^−1^) and uracil (20 mg l^−1^) as appropriate) was used for selective growth. All yeast media components were supplied by Sigma Aldrich.

### Regulatory part extraction pipeline and homology filtering

Candidate regulatory regions were extracted for the 709 selected *S. cerevisiae* genes^51^, and the orthologue IDs from the 10 selected yeast species were obtained from YEASTRACT+^54^ by BLAST sequence homology alone (Supplementary Table S1). Pairwise species divergence was calculated using TimeTree v5^55^, and taxonomic trees were generated by phyloT v2. For each species, promoter and terminator regions were extracted from a high-quality annotated reference assembly (NCBI assemblies in Supplementary Table S1) using custom Python scripts. Orthologues were located in each annotation by exact, case-insensitive matching of their identifiers to the GFF qualifiers gene, Name, locus_tag, ID, protein_id, transcript_id and/or gene_id. Coding-sequence boundaries were defined as the outermost CDS coordinates across all annotated isoforms, so that introns within the gene did not affect region definition. Sequences were then extracted from the reference genome by coordinate, and sequences from genes on the minus strand were converted to their reverse complement. Promoters were defined as the sequence spanning up to 500 bp upstream of the start codon (excluding the ATG) and terminators as up to 200 bp downstream of the stop codon. Promoters were excluded if an annotated protein-coding gene on the opposite strand overlapped the 650 bp upstream of the start codon (a potential divergent promoter) and were truncated at the end of any upstream same-strand gene, being retained only if at least 300 bp remained. Terminators were excluded if a same-strand gene began within 350 bp downstream of the stop codon and were truncated at the coding end of any convergent gene in that window, being retained only if at least 150 bp remained. Only genes with a correctly annotated ATG start codon at the starting coordinate were retained.

To remove sequences with homology to the *S. cerevisiae* genome, promoter and terminator sequences were searched against the S. cerevisiae S288c reference genome (R64, GCF_000146045.2) using BLASTN (BLAST+ v2^56^) with a reduced word size of 7 and low-complexity masking disabled, to detect extended local homology that would be missed by exact k-mer matching. Any sequence with at least one alignment with a bit score above 50 (approximately E < 1e-5) was removed. Likewise, to obtain the mutually non-homologous set, all promoter and terminator sequences passing the *S. cerevisiae* filter were compared all-versus-all with BLASTN under the same sensitive settings as above, in three comparisons: promoters against promoters, 3’UTRs against 3’UTRs, and promoters against 3’UTRs. Sequence pairs with at least one alignment above 50 bits were defined as conflicting, keeping the strongest bit score per pair. Because masking was disabled, homopolymeric and other low-complexity tracts also generated conflicts, which removed sequences containing them. Each sequence was assigned a cumulative conflict score, the sum of the strongest bit scores across all its conflicting pairs, and sequences were evaluated in order of increasing score (ties broken by longer length, then identifier). A sequence was retained only if it did not conflict with any previously retained sequence. A final all-versus-all manual BLASTN search of the retained set was used to confirm that no pair had an alignment above 50 bits. For confirmation, L_max_ across the resulting library was calculated using an internal Python script as well as the Repetitive Parts Calculator^21^. Lastly, the final set of sequences were screened on both strands for recognition sites of BsaI, BsmBI, SapI, and NotI, and any sequence containing at least one site was removed.

Pairwise sequence diversity was assessed using normalised Levenshtein distance, calculated between all sequence pairs and divided by the length of the longer sequence (python-Levenshtein 0.27.6), and normalised Hamming distance, calculated for equal-length sequences. Both range from 0 (identical) to 1 (maximally different); where the expected normalised Hamming distance for unrelated sequences of uniform composition is 0.75.

### Feature engineering, clustering and diversity sampling

The following workflow was used for both extracted promoters and 3’UTRs, differing only in the positional regions used. Sequences were first divided into positional regions defined relative to the start codon (promoters: distal seq[: -250], proximal seq[-250: -150], core seq[-150: -1]) or stop codon (3’UTRs: proximal seq[+1: +50], mid seq[+50: +150], 3’term seq[+150: end]). Within each region, all overlapping k-mers of k=5 to 8 were extracted, where each k-mer was tagged with its region of origin, so that identical k-mers in different regions were treated as distinct features and coarse positional information was retained. Tagged k-mers were pooled into a single vocabulary per library using scikit-learn’s CountVectorizer. K-mers present in more than 50% of sequences were excluded, and the remaining features were limited to the 50,000 most frequent terms to remove uninformative ubiquitous k-mers and extremely rare features. Counts were then converted to TF-IDF weights (scikit-learn TfidfTransformer), which down weight k-mers common across the library and emphasise those that distinguish sequences from one another.

Dimensionality reduction was performed using UMAP (Euclidean metric, n_neighbours = 50, min_distance = 0.1, random_state = 42) on the sparse TF-IDF matrices. Two embeddings were generated from the same matrix: a 50-dimensional embedding used for clustering, and a separate 2D embedding for visualisation. Clusters were identified in the 50D space using HDBSCAN which is density-based, does not require a specified number of clusters and labels sequences in low-density regions as noise. We used excess-of-mass (EOM) cluster selection with a minimum cluster size of 20 and minimum samples of 15. UMAP n_neighbors and HDBSCAN parameters were chosen empirically by iterating over a range of values, considering cluster number, noise fraction and cluster quality metrics. The latter were summarised with the Calinski-Harabasz, silhouette and Davies-Boulding indices. Sequences from *S. cerevisiae* and 100 random sequences (0.2-0.5 GC content, 500bp length promoters and 200bp 3’UTRs) were included in the embedding and clustering as references but were not used for selection.

Lastly, with the resulting clusters from each library, 300 sequences were selected to maximise coverage of sequence space: 25% drawn at random from noise sequences, and 75% allocated across clusters in proportion to size, split equality between sequences nearest the cluster centroid (the mean of the member’s coordinates in the 50D embedding; Euclidean) and random cluster members, with any unfilled noise quota reallocated to clusters (seed 42).

### Data analysis

Sequence analysis, clustering and statistics were performed in Python 3.12.12 using NumPy, pandas, SciPy, scikit-learn, umap-learn, hdbscan, Biopython and Levenshtein, with plots produced in matplotlib, seaborn or GraphPad Prism. Unless otherwise stated, values are the mean of at least three replicate averages (± SD). Differences in expression across clusters or species were tested with Kruskal-Wallis tests, and 95% confidence intervals for group medians were estimated by bootstrap resampling (2,000 resamples). Associations between cluster assignment and species were quantified with the adjusted Rand index, and between GC content and UMAP coordinates with Pearson correlation. Throughout the manuscript, differences were considered significant at p ≤ 0.05 after correction for multiple testing.

### Part library validation, cloning and screening

From the subset sequences selected for each library, all regulatory parts were synthesised by Twist Bioscience in the YTK part format^1^ in the pStA0^57^ holding vector. Tester constructs were designed as standard YTK level 1 assemblies, using a yeast codon-optimised yEGFP^58^ as the coding sequence, and adding two modified YTK connector parts and a lacZ drop-in part. First, the part under test was replaced with a BsaI-flanked lacZ cassette, so that any synthesised promoter or 3′UTR could be cloned in its place with blue-white screening, while the complementary part was held constant: the PGK1 terminator in the promoter tester and the PGK1 promoter in the 3′UTR tester. Second, one connector in each tester was replaced by a synthetic connector carrying an mRuby–tENO2 terminator cassette flanked by YTK connector arms, to report on neighbouring transcription. In the promoter tester, a synthetic ConR part carrying mRuby–ENO2 in reverse orientation, directly adjacent to the promoter position, was combined with the standard ConLS (YTK002) part. In the 3′UTR tester, the standard ConR (YTK067) part was combined with a synthetic ConLS part carrying mRuby–ENO2 as a second transcriptional unit downstream of the inserted 3′UTR. The synthesised parts, together with the PFY1 promoter^59^, all YTK promoters and all YTK UTRs, were cloned into the tester vectors by Golden Gate assembly with BsaI-HF (NEB). Assemblies were chemically transformed into NEB 10-beta cells, recovered in 100 µl SOC for 60 min at 37 °C in 96-well plates, and plated on LB agar with chloramphenicol, IPTG (0.1 mM) and X-gal (40 µg ml^−1^)

For each construct, a single white colony was grown in 500ul of LB with chloramphenicol in deep-well-plates (DWP) where 250 µl were used to prepare a glycerol stock. Then 100 µl from the remaining cell resuspension was centrifuged, the supernatant removed, and the cells lysed in 40 µl 20 mM NaOH at 100 °C for 10 min to release plasmid DNA. After a second centrifugation, 20 µl of the supernatant was transformed directly into 100 µl of competent S. cerevisiae BY4741 cells prepared in 96-well plates using the lithium acetate method with a 14 min 42 °C heat shock followed by a 10 min recovery in 5 mM calcium chloride prior to plating on appropriate selective media^7^. One colony per transformant was grown in deep-well plates (DWP) for 3 days and cryopreserved at −80 °C. In parallel, the grown cultures were used to inoculate three separate DWP with fresh media and grown for 24h at 30 °C, 850 rpm and in a plate shaker incubator (Stuart SI505) with humidity control. To measure optical density and fluorescence, culture pellets were washed and re-suspended in 1 ml PBS before 200 µl were transferred to black clear bottom microtiter plates (BMTPs; Greiner). All density and fluorescence readouts were performed in an Infinite F Nano+ microplate reader (Tecan). OD was measured at 600 nm, GFP was measured at λEx/λEm = 485/535 nm, and mRuby fluorescence was measured at λEx/λEm = 560/620 nm. Fluorescence was reported as normalised to the corresponding OD value.

### Combinatorial yeGFP libraries and flow cytometry

Combinatorial yeGFP libraries were constructed from pools of the promoter and 3′UTR parts. Individual constructs from glycerol stocks were grown in 96-well plates for 18 h at 37 °C and spotted onto LB agar with chloramphenicol using a microplate spot plater, then grown for a further 18 h. Spots of equal density were pooled and plasmid DNA was extracted by miniprep, giving one pool per library for promoters and 3’UTRs. Each pool was then combined with the fixed PGK1 terminator (promoter library) or PGK1 promoter (3′UTR library) and assembled into a YTK KanR/ColE1 backbone along yEGFP, a CEN6/ARS and URA YTK cassettes by Golden Gate assembly with BsaI-HF (NEB). Reactions were treated with Exonuclease V (RecBDC, NEB) to remove unassembled DNA and transformed directly into *S. cerevisiae* in triplicate.

For flow cytometry, cell suspensions were prepared in biological triplicate from either liquid overnight cultures or colonies scraped from plates, resuspended in sterile PBS and counted with respect to an OD600 of 1.0 being roughly 3 x 10^7^ cells/ml. 1x10^6^ cells were added to a V-shaped 96 well plate, and centrifuged at 3000g for 5 minutes at 4°C, supernatant discarded and cells resuspended in FACS Binding Buffer (150mM NaCl, 10mM Tris pH 7.4, 10mM CaCl_2_, 1% Heat inactivated FCS). Cells were washed a further two times in FACS Binding Buffer and resuspended in 150ul of Binding Buffer for acquisition. Data was acquired on CytoFLEX S at the University of Nottingham Flow Cytometry Facility in plate loader mode, using a 488nm laser and 525/40 emission filter set. Data was analysed in Kaluza Analysis 2.4. After excluding debris FSC-A / SSC-A, and doublets FSC-H / FSC-Width, histograms of live cell counts versus 525nm fluorescence were produced and overlayed. Data from three distinct biological replicates was merged. At least 117,000 events, or 88,000 single cell events were included per merged sample.

### Cloning, characterisation and sequencing for stability experiments

For each of five genes (mvaS, mvaE, crtI, crtE and crtYB), the full promoter and 3′UTR libraries were combined in a single combinatorial transcription-unit (TU) library. At least 5,000 colonies from each TU library were pooled and miniprepped, giving five TU libraries. The five TU libraries were combined in equimolar ratios and assembled into a level 2 YTK vector carrying a *HIS3* marker, a CEN6/ARS origin and a ColE1 origin with kanamycin resistance, creating a combinatorial five-gene pathway library. Assemblies were treated with Exonuclease V (RecBDC; NEB), transformed into *E. coli* NEB 10-beta and verified by whole-plasmid sequencing, then transformed into yeast.

Colonies with similar phenotypes, ranging from yellow to reddish-orange, were picked from yeast transformations and grown in SC–His, alongside a vector control. Initial cultures were grown for 48 h to saturation, and OD was measured to calculate generations from the change in OD over each growth cycle. Stability was assessed in 96 deep-well plates or 10 ml cultures, passaged daily for 14 days by 1:100 or 1:1000 dilution into fresh [medium] using multichannel pipettes. Each day, 100 µl was removed to produce a glycerol stock and the rest was pelleted. To recover plasmid sequences from yeast, pellets from single colonies or grown cultures were lysed in 40 µl of 20 mM NaOH at 100 °C for 10 min, and the supernatant was either transformed into *E. coli* NEB 10-beta or used as template for PCR with Phusion or Q5 polymerase (NEB).

Whole-plasmid and amplicon sequencing were performed by Full Circle Labs and analysed with a custom Python pipeline. Each of the five genes and every promoter and terminator in the libraries was searched for in each read, on both strands. Candidate loci were located by exact 12-mer seed matches and confirmed by Smith–Waterman local alignment (parasail; match +2, mismatch −3, gap open 5, gap extension 2). A part was called as present when the alignment had at least 80% identity and spanned at least 70% of the part’s length. After each call the aligned region was masked and the window realigned, allowing up to eight copies of a part per read, and overlapping hits to the same part were collapsed. Reads containing all five genes were scored as fully assembled and the remainder as misassembled, and a read was scored as carrying a repeat when any promoter or terminator was called two or more times. Parts were assigned to transcription units as the nearest upstream promoter and downstream terminator of each gene on the read, within 600 bp and of the correct class. Metrics were calculated for all retained reads and for fully assembled reads only, and libraries were compared by Fisher’s exact test with Benjamini–Hochberg correction (FDR 0.05).

## Acknowledgements

This project has been made possible in part by grant 2024-349883 from the Chan Zuckerberg Initiative DAF, an advised fund of the Silicon Valley Community Foundation, and was supported by UK Research and Innovation (UKRI) through the Biotechnology and Biological Sciences Research Council (BBSRC) as part of the GlycoCell Engineering Biology Mission Hub (BB/Y008472/1). The authors also gratefully acknowledge the University of Nottingham Flow Cytometry Facility for their support and assistance in this work.

## Supplementary Figures S1-S6

**Figure S1.**
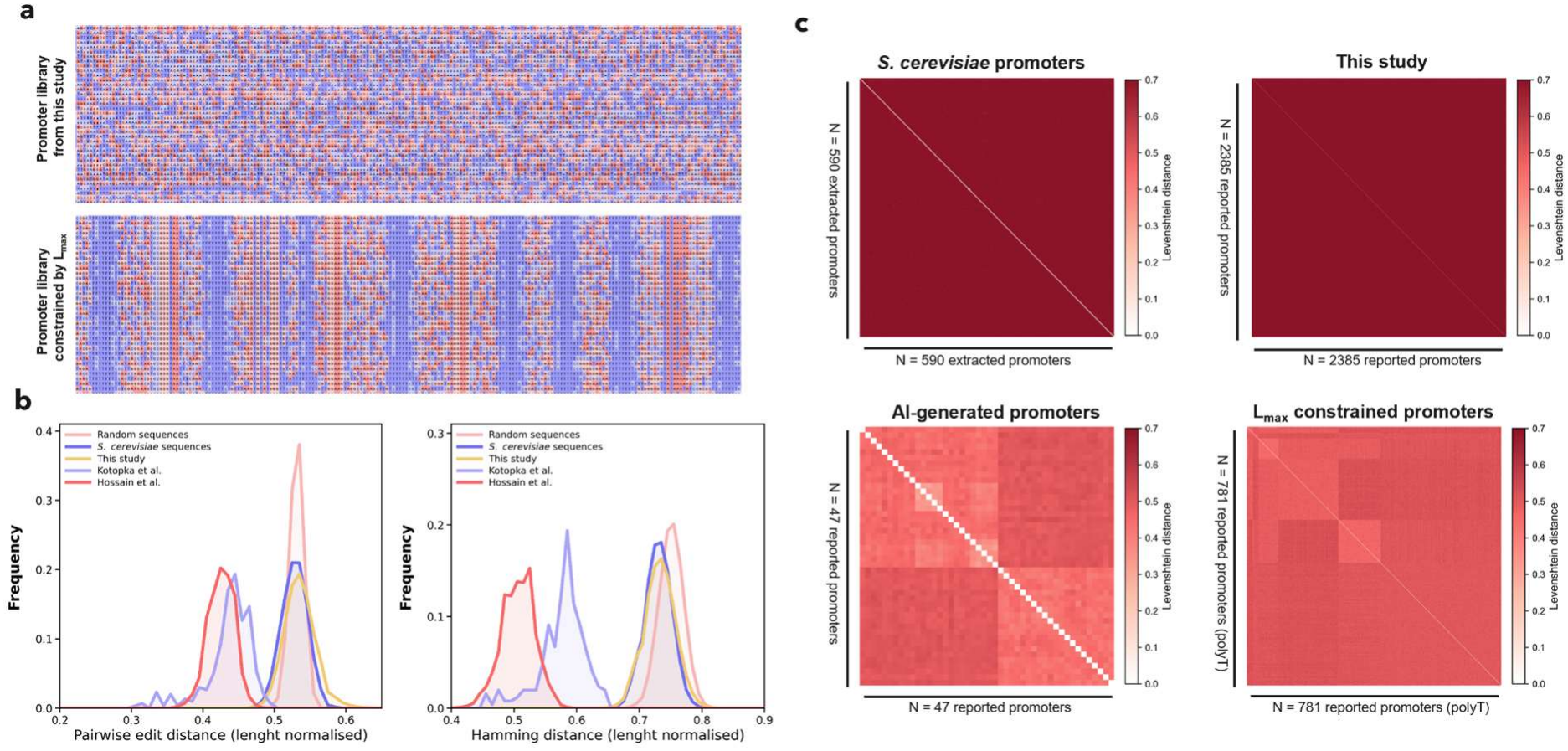
Edit distance matrix and distribution for promoter sequences generated by different methods. a) Illustrative pairwise alignment snapshots of promoter sequences generated in this study (top) and generated previously by L_max_ alone (bottom)^21^ (not exhaustive; not all sequences are displayed). (b) Distributions of length normalised pairwise edit (Levenshtein) (left) and equal length Hamming (right) distance between all sequence pairs within each promoter set^21,32,51^. (c) Pairwise distance from (b). Each cell is the distance between a pair of sequences, coloured as shown by the scale bar.

**Fig. S2.**
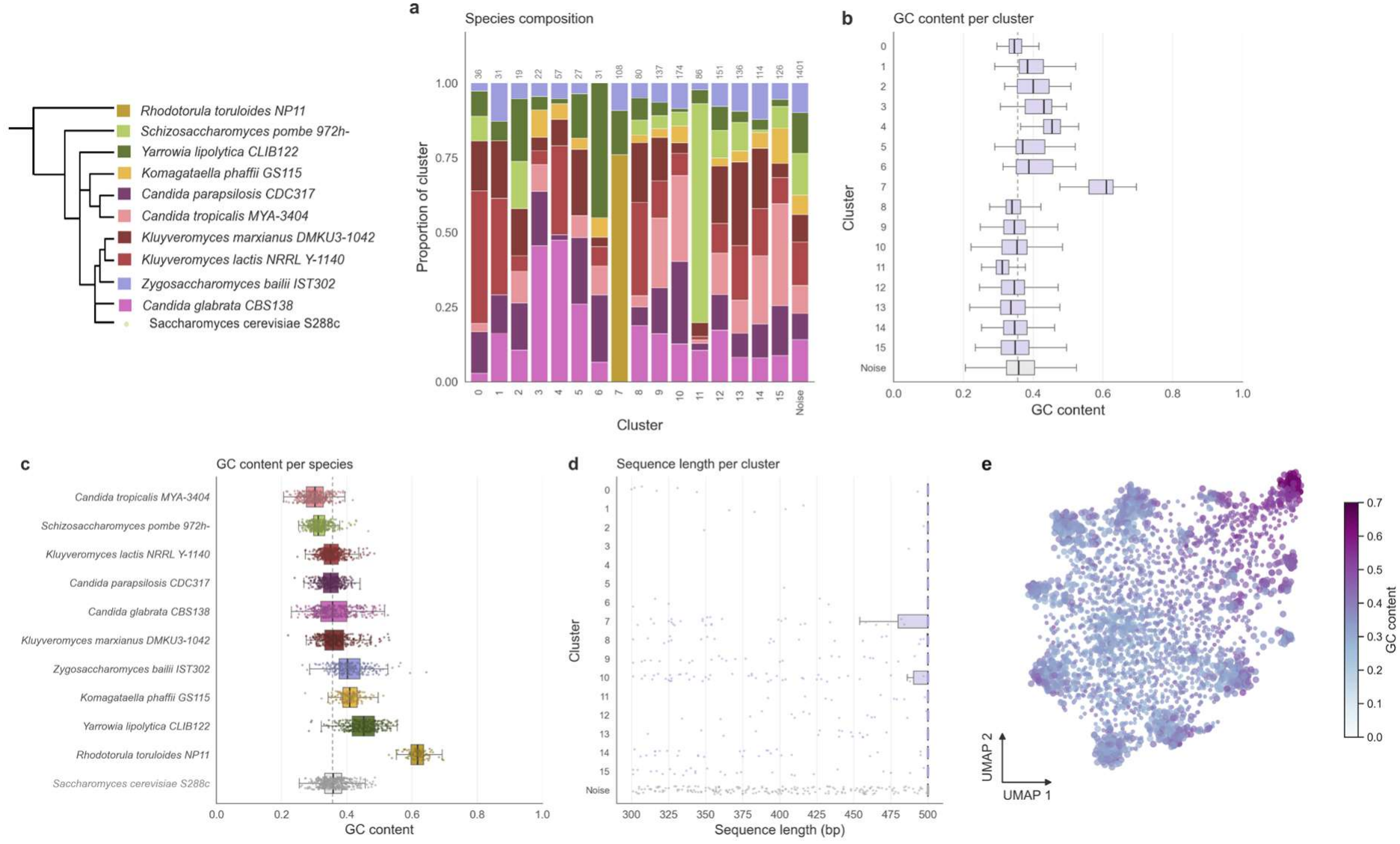
Composition of promoter clusters from HDBSCAN. (a) Stacked species composition of each cluster, shown as the proportion of promoters from each subselected species. Numbers above bars indicate the N sample size of each resulting cluster. (b) GC per cluster as box plots. The dashed line marks the library median GC, and whiskers show 1.5x IQR. (c) GC per species sampled as box plots, with all sequences overlaid as points, and the dashed line shows the library median. (d) Sequence length per cluster as box plots, with very sequence overlaid as points. (e) Promoter UMAP projection as in Fig. 2, coloured by GC content fraction.

**Fig. S3.**
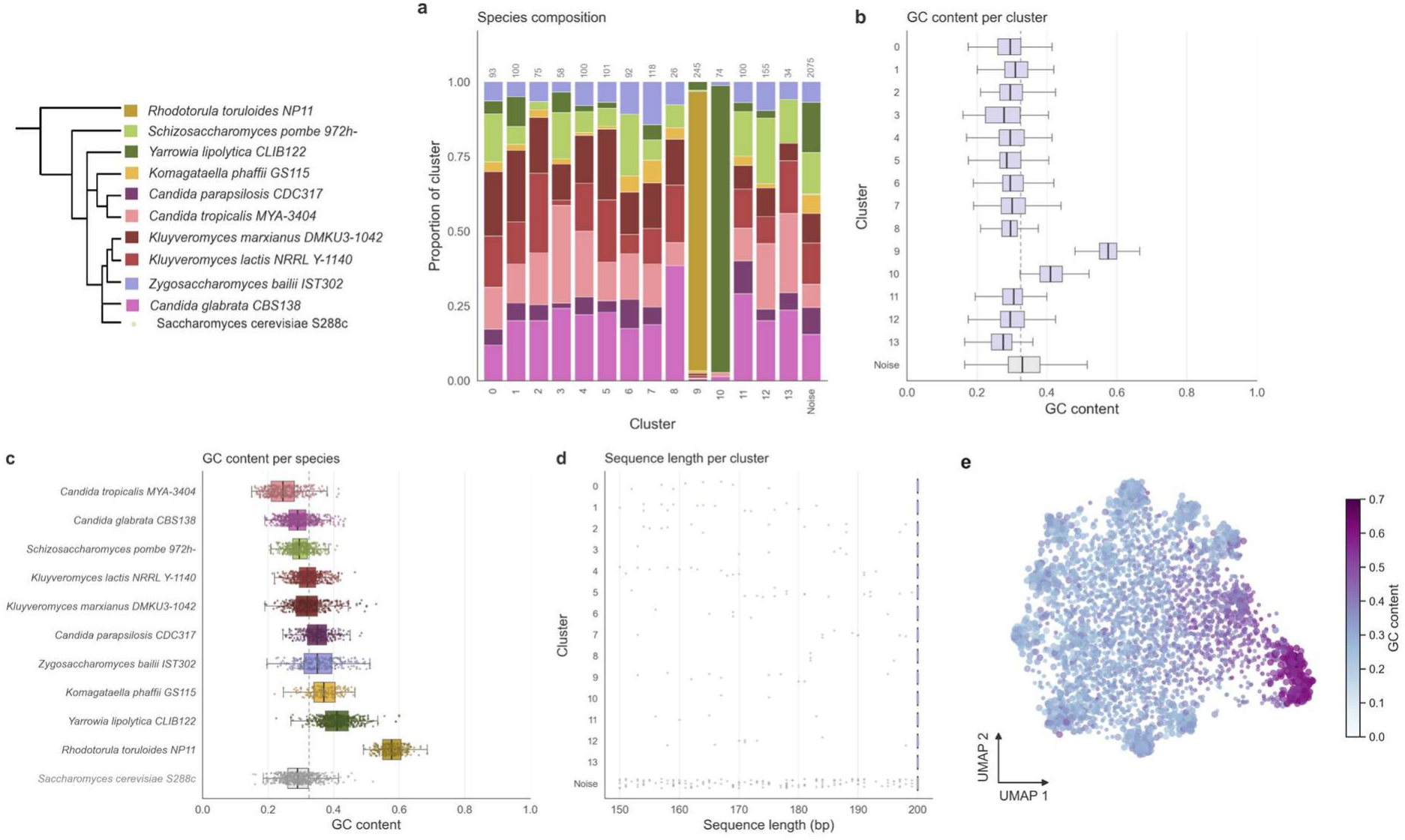
Composition of 3’UTRs clusters from HDBSCAN. (a) Stacked species composition of each cluster, shown as the proportion of 3’UTRs from each subselected species. Numbers above bars indicate the N sample size of each resulting cluster. (b) GC per cluster as box plots. The dashed line marks the library median GC, and whiskers show 1.5x IQR. (c) GC per species sampled as box plots, with all sequences overlaid as points, and the dashed line shows the library median. (d) Sequence length per cluster as box plots, with very sequence overlaid as points. (e) 3’UTRs UMAP projection as in Fig. 2, coloured by GC content fraction.

**Figure S4.**
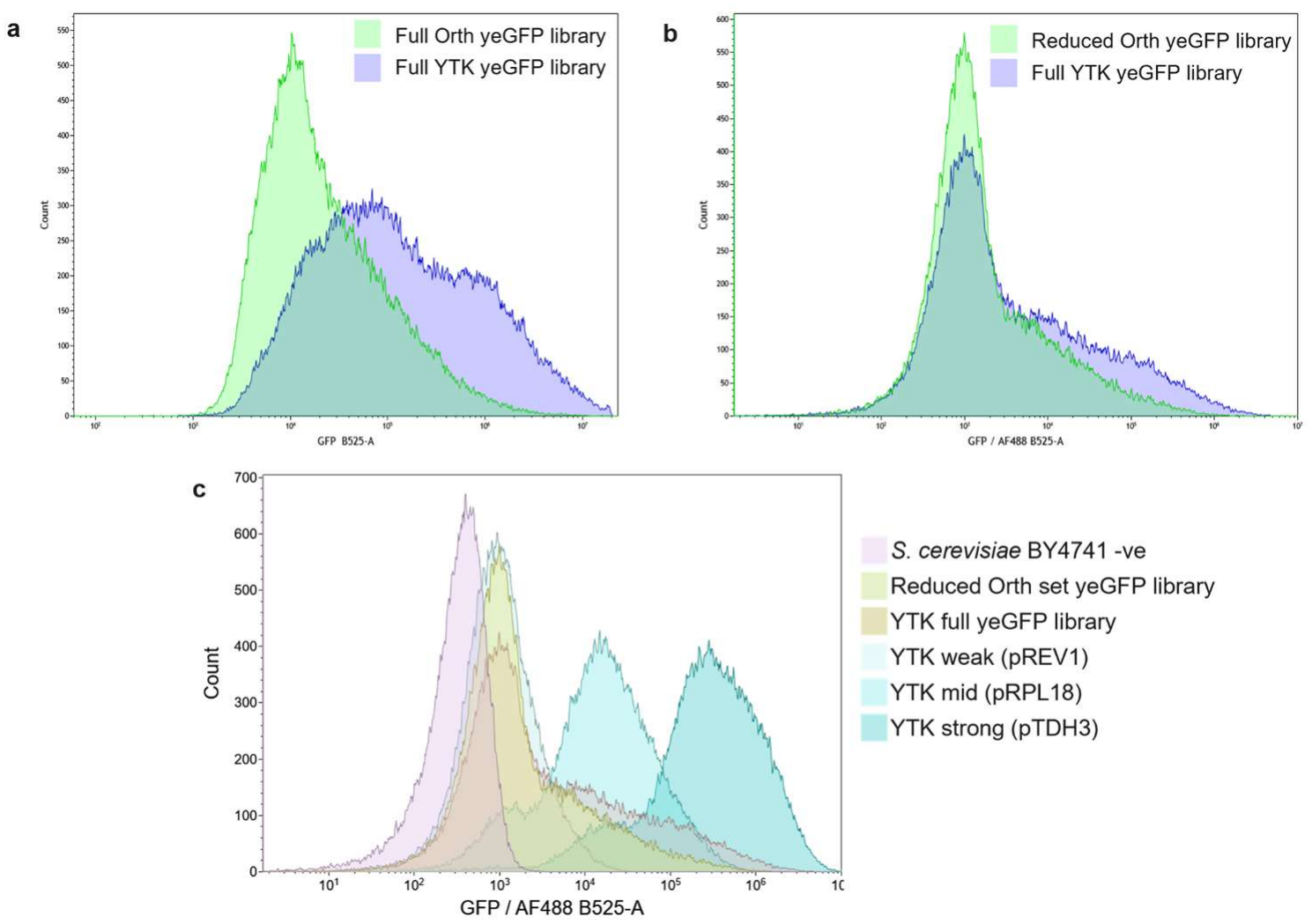
Flow cytometry of combinatorial yeGFP libraries built with Orth and YTK parts. (a) Histograms of yeGFP fluorescence (525/40 nm) for the combinatorial libraries built from the full Orth and YTK sets. Histograms show single-cell events merged from three biological replicates (b) As in (a), for the reduced Orth library that includes 19 promoters and 6 3’UTRs chosen to match the expression profile of the YTK parts, compared to YTK. (c) As in (b), with controls added: wild-type BY4741 cells, and populations expressing yeGFP from a single weak, medium and strong promoter controls (pREV1, pRPL18, pTHD3).

**Figure S5.**
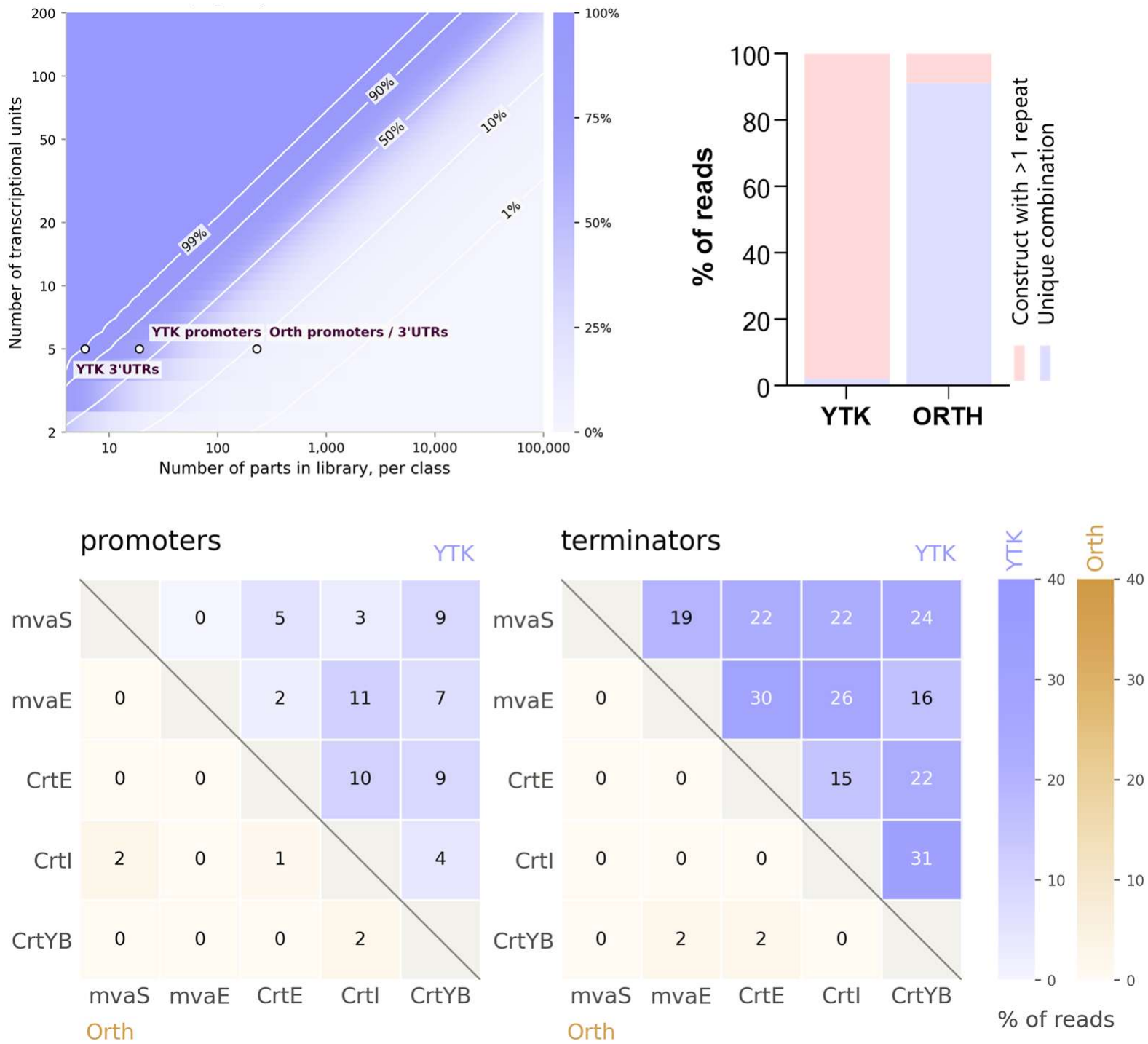
Observed repetition matches predicted frequencies from collection size. (a) Probability that a design contains at least one repeated element, as a function of the number of parts available per class by the number of TUs. Values are calculated according to Eq.1 (Results 2.4). Points mark the collections used here at five TUs as individual classes. (b) Percentage of fully assembled constructs carrying only distinct parts versus at least one repeated element. (c) Percentage of constructs in which two TUs carried the same part, for every pair of positions, for promoters (left) and 3’UTRs (right). YTK is plotted above the diagonal and Orth below.

**Figure S6.**
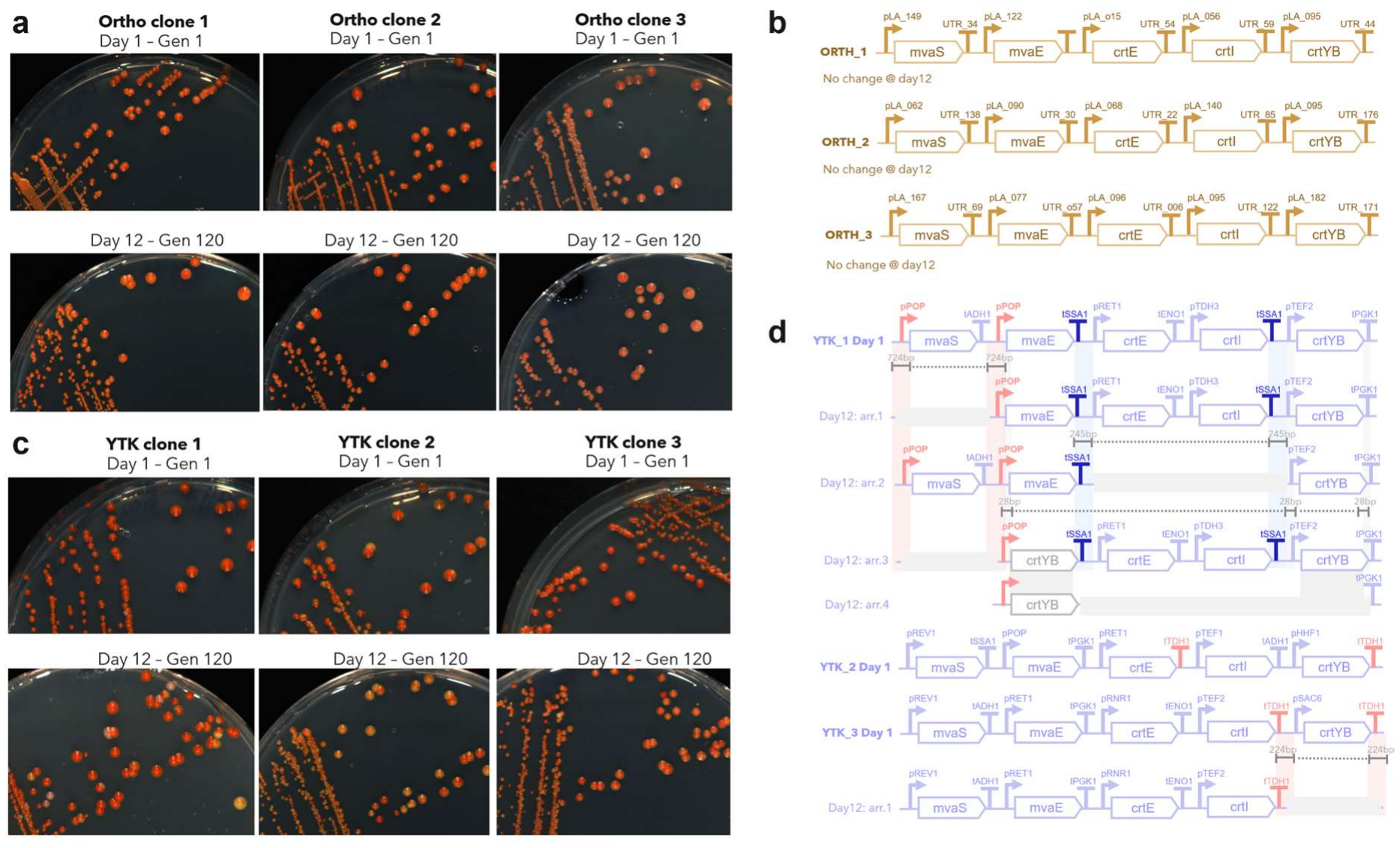
Constructs carrying repeated elements re-arrange during propagation. Full pictures of re-streaks are shown in (a) and (c), re-streaked from the clone stock at day 1 (top panels) and at day 12 (lower panels), after approximately 120 generations. (b) Whole-plasmid sequencing of the three Orth-derived clones at day 1 and day 12 showed no change in sequence after propagation. (d) Re-arranged products recovered from YTK pigmentation variants at day 12, compared to the parental construct. Repeated elements are coloured; sequence deletions shown as grey bands.

